# Levels of BMP Within the Early Foregut Determine Subsequent Organ Domain Competence

**DOI:** 10.64898/2026.12.16.773031

**Authors:** Jake A Le Suer, Scott A Rankin, Pushpinder S Bawa, Amelia J Jay, Taylor M Matte, Feiya Wang, Anoosheh Tajsharghi, Laertis Ikonomou, Aaron M Zorn, Finn J Hawkins

**Author notes:** Correspondence should be addressed to Finn J Hawkins.

## Abstract

Growth factor-mediated tissue interactions and gradients pattern the endoderm to induce cell type- and location-specific lineage commitment in the developing gut tube. During early foregut patterning, tightly controlled dynamic, temporal and spatial regulation of evolutionarily conserved signaling pathways such as BMP, Wnt, FGF, and RA is essential in specifying unique organ domains. The directed differentiation of pluripotent stem cells (PSCs) has proven to be a useful model to elucidate the signaling required for proper endoderm patterning. Here we leverage this approach using human induced pluripotent stem cells (hiPSCs) paired with the systematic statistical methodology of multifactorial design of experiment (DOE) to investigate the roles of BMP and TGF-β signaling on early foregut patterning. We find that discrete low levels of BMP signaling in the early foregut are critical for subsequent lung competence and that increasing BMP inhibition patterns the foregut towards more anterior pharyngeal pouch organ domains at the expense of lung. Precise levels of BMP signaling during early foregut patterning dictate later organ competence across *Xenopus*, murine, and human models of endoderm development. This data highlights the importance of dose-dependent effects of signaling pathways on cell fate decisions and demonstrates how precise modulation of signals increases the developmental relevance of iPSC directed differentiations.

## Introduction

Following gastrulation, the definitive endoderm (DE) forms the gut tube, which through a complex series of growth factor mediated patterning steps between the epithelium and mesenchyme is specified into discrete endodermal organ domains (1)(2). Anterior-posterior (A-P) patterning of the gut tube represents the first broad developmental juncture, that subdivides the endoderm into foregut, midgut, and hindgut domains (3)(4). Along the A-P axis, the foregut will give rise to the pharyngeal pouches (and their derivatives), thyroid, esophagus, lung, stomach, liver, proximal duodenum and pancreas. Much progress has been made in determining the growth factors required for cell fate determination in the foregut. The elegance with which this small, transient population of foregut endoderm is rapidly patterned through overlapping signaling pathways into distinct, diverse, yet neighboring organ domains with specificity requires further understanding. Here we focus on the effects of signaling gradients in early foregut patterning to better understand this critical time in development and to inform directed differentiation strategies to generate foregut lineages from iPSCs.

The Bone Morphogenetic Protein (BMP) pathway plays a major role in early embryonic development during foregut vs. hindgut specification (5)(6). A member of the TGF-β superfamily, signal transduction of BMP activates the downstream effectors Suppressor of Mothers Against Decapentaplegic (SMAD) 1,5 and 9, which interact with SMAD4 and translocate to the nucleus to directly or indirectly interact with other transcription factors and regulate downstream gene expression (7). The timing of BMP signaling within the gut tube is critical. Initially, BMP and Wingless-related integration site (Wnt) signaling are suppressed anteriorly by inhibitors secreted from the ventral mesendoderm to restrict posterior gut tube fate and establish the foregut (6)(8)(9)(10)(11)(12). SMAD 1/5/9 activity is then detected in the ventral foregut and represses dorsal foregut fates (6)(13). Hours following foregut induction, activation of combinations of BMP, Wnt, Fibroblast Growth Factor (FGF), and other signals specify discrete foregut organs. For example, Wnt and BMP signals are required for lung specification, while FGF and BMP signals are required for thyroid fate (11)(14)(15)(16)(17)(13).

BMP signaling is a classic example of a dose-dependent pathway, whereby the intensity and duration of signal, mediated through the expression and levels of receptors, ligands, and antagonists, can significantly alter gene regulation and cell fate (18)(19)(20). For example, SMAD1 and the Wnt effector β-catenin jointly occupy hundreds of cis-regulatory DNA elements, coordinating the expression of foregut and hindgut genes (6). Thus, it is critical to understand how levels of BMP act to specify discrete foregut organ competence, both directly and through interactions with other signaling pathways. Unlike many in-vivo models, the iPSC directed differentiation platform is highly amenable to precise and multifactorial modulations of signaling pathways to understand their effects and interactions within a biological system. Over the past decade, significant progress has been made through targeting conserved signaling pathways to recapitulate developmental programs in human iPSCs. Similar to findings in-vivo, the timing and combination of signals are crucial for proper specification of iPSCs to distinct endodermal tissues and cell types. Prior work suggests that patterning of iPSC-derived foregut into anterior domains requires inhibition of BMP and TGF-β to suppress posterior fates and induce expression of anterior foregut markers SOX2 and HHEX (21). Inhibition of BMP and TGF-β signaling renders the iPSC-derived foregut receptive to subsequent patterning stages to induce respiratory, thymic and thyroid fates (16)(22)(23)(24)(25)(26)(27). Despite this progress, directed differentiations of iPSCs to specific anterior foregut lineages are relatively inefficient and highly variable. Since Wnt and BMP are sufficient to specify lung (17)(13) we speculated that, despite the expression of canonical foregut markers in these differentiations, there are additional variables required to pattern the foregut for subsequent lung competence.

In this study we hypothesize that given the dose-dependent nature of SMAD signaling, discrete levels of BMP and TGF-β within foregut endoderm are necessary for specification of different foregut organ domains and this is not well represented in current reductionist iPSC and explant models. We utilize the human iPSC directed differentiation platform, along with the multifactorial Design of Experiment (DOE) statistical approach to interrogate the contributions of, and interactions, between key signaling pathways during early gut tube patterning. We find that levels of BMP, but not TGF-β activity, are critical in priming the early foregut, in a graduated posterior-to-anterior manner, altering subsequent organ competence. Low levels of BMP signaling pattern the early foregut towards anterior domains including pharynx, at the expense of lung specification while intermediate levels increase the efficiency of lung specification in the human iPSC platform. We observe similar findings in *Xenopus* foregut explants, where intermediate levels of BMP inhibition expand the lung domain significantly. Our data illustrates the importance of signaling gradients during early foregut organogenesis regulating later developmental competence and lineage specification.

## Results

### Intermediate levels of BMP signaling after definitive endoderm induction promote respiratory fate specification

Prior work determined that a combination of BMP and TGF-β inhibition synergistically patterns DE into anterior foregut endoderm during the directed differentiation of iPSCs (21). Low efficacy and highly variable efficiency in the generation of gut tube derived organ progenitors, however, may suggest incompletely patterned iPSC-derived anterior foregut endoderm. To better define the variance of AFE-derived lineage specification in the human model system, we analyzed the efficiency of lung specification in human directed differentiation protocols across 18 iPSC lines and 43 total differentiations and observed a mean NKX2-1 score of only 20.72% +/- 15.90 (Supplemental Figure 1A). DE induction from these differentiations was generally high and we observed no correlation between DE efficiency and NKX2-1 induction efficiency (Supplemental Figure 1B). Thus, we posited A-P patterning of DE as a potential source of inappropriate specification, that might lead to impaired induction of lung cell fate. We first sought to understand the effect of different levels of BMP and TGF-β activity during foregut patterning with a focus on lung specification. We utilized our previously published bi-fluorescent iPSC reporter line, BU3 NKX2-1^GFP^;P63^tdTomato^ (BU3-NGPT) (24) to identify the emergence of lung progenitors based on the expression of NKX2-1^GFP^, since NKX2-1 is the earliest known marker of lung epithelial cell fate (28). BU3-NGPT iPSCs were differentiated in our established lung directed differentiation protocol (23). After DE induction, cells were treated with standard (2μM) vs. lower (1μM) concentrations of the BMP inhibitor Dorsomorphin (DSM) and standard (10μM) vs. lower (5μM) concentrations of the TGF-β inhibitor SB431542 (SB) for three days (21). Cells were then treated with the GSK3 inhibitor CHIR99021 (CHIR) to drive activation of Wnt signaling and human recombinant BMP4, as both are previously described to specify lung fate (16). Subsequently we assessed treatment groups by live cell imaging and flow cytometry for expression of NKX2-1^GFP^ on day 15 of differentiation (Supplemental Figure 1C)(23)(25). Lower concentrations of DSM and SB led to a 12-fold increase in the percentage of cells expressing NKX2-1^GFP^ (Figure 1A; Supplemental Figure 1D, 1E and 1F). We confirmed lung competence of the 1μM DSM/5μM SB treatment group, patterning NKX2-1^+^ cells towards proximal airway and distal alveolar lung epithelial fates using established differentiation strategies (24)(25). Cells patterned proximally possessed the ability to differentiate into a mucociliary epithelium in air-liquid interface (ALI) whereas those patterned distally upregulated of Alveolar Type II cell markers, such as Surfactant Protein C (*SFTPC*) (Supplemental Figure 1G and 1H). Next, we sought to understand the individual contributions of BMP and TGF-β signaling levels and their potential interactions on NKX2-1 expression. We utilized DOE, a statistical framework that allows for systematic investigation of the effects that multiple factors, changed simultaneously, can have on a single or several response variables. This methodology can detect both single-factor effects (main effects) and effects due to factor interactions. Although DOE has been extensively used in optimization of industrial processes, including bioprocesses, only lately has its usefulness in PSC biology and directed differentiation been appreciated (29)(30). We designed a full factorial experiment, testing every combination of 7 levels of BMP-inhibition by DSM (0μM-2μM) and 7 levels of TGF-β-inhibition by SB (0μM-10μM) and assessed NKX2-1^GFP^ expression by flow cytometry (Figure 1B and 1C). Main effect analysis of DSM (averaging NKX2-1^GFP+^ scores of every level of SB for each level of DSM) revealed this effect was statistically significant and that an intermediate dose generated maximal NKX2-1 induction (p<0.0001). Main effect analysis of SB conversely revealed no significant differences of inhibitor concentration on NKX2-1 expression levels (p=0.4905) (Figure 1D and 1E). Individual effect analysis again demonstrated the dose-dependent effect of DSM and found no significant interactions between DSM and SB (Figure 1F and 1G). Importantly, intermediate levels of BMP promoting NKX2-1 induction were confirmed in 3 additional iPSC lines and these data suggested that the optimal dose of DSM for lung lineage specification differed slightly for each of the 3 lines tested (Figure 1H, 1I and 1J). Taken together these results indicate a dose-dependent role of BMP signaling, but not TGF-β, during gut tube patterning to prime the developing foregut towards a lung competence.

**Figure 1.**
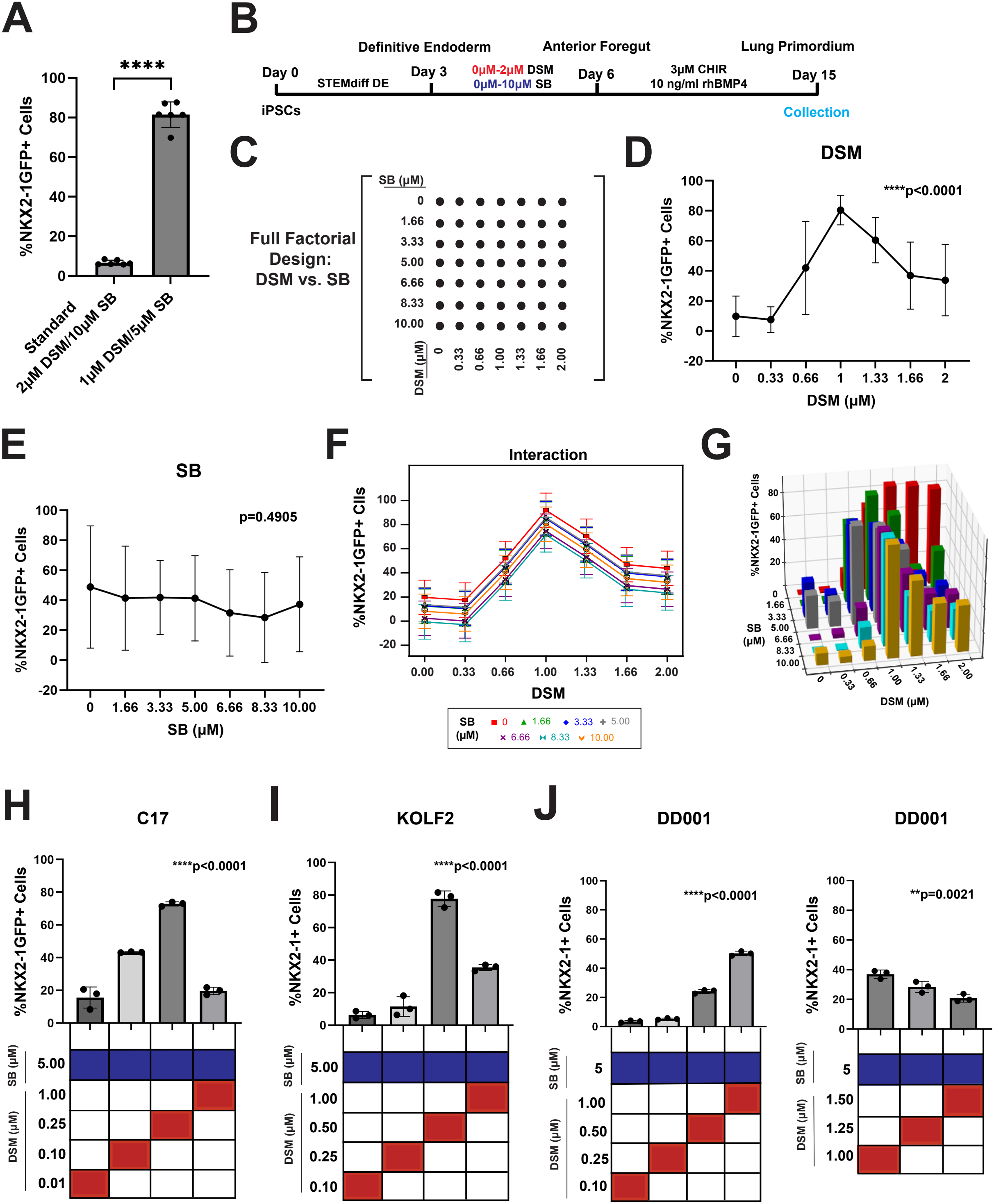
BMP but not TGF-β exerts dose dependent effects on NKX2-1 induction. A.) Percentage of NKX2-1^GFP+^ cells in differentiated BU3 NGPT iPSCs at day 15, quantified by flow cytometry, between treatment groups. Lines with error bars indicate mean ± SD (****=p<0.0001). N=3 = experimental replicates per treatment condition from independent wells of a differentiation in 2 biologically independent experiments. B.) Schematic overview of the directed differentiation strategy of iPSCs to NKX2-1^GFP+^ lung progenitors for DOE. Concentration ranges of DSM and SB are shown in red and blue respectively. Samples collected for assessment of NKX2-1^GFP+^ expression by flow cytometry at day 15. C.) Schematic overview of DSM and SB combinations tested in full factorial DOE. n = 1 per each of the 49 total experimental conditions. D.) Concentration dependent main effects of DSM on NKX2-1^GFP+^ percentage. Each point represents that average of all 7 SB doses at the given DSM concentration. Error bars represent least significant difference (LSD). E.) Concentration dependent main effects of SB on NKX2-1^GFP+^ percentage. Each point represents that average of all 7 DSM doses at the given SB concentration. Error bars represent least significant difference (LSD). F.) Interaction plot demonstrating NKX2-1^GFP+^ percentage for all DSM and SB concentrations in the DOE analysis. DSM doses are shown on the x-axis. SB doses are annotated in the lower panel by different shapes/colors. G.) 3D Surface graph of the factorial model. x axis = DSM concentrations, y axis = SB concentrations, z axis = NKX2-1^GFP+^ percentage. H.) Percentage of NKX2-1^GFP+^ cells in the differentiated C17 iPSC cell line, quantified by flow cytometry, at different concentrations of DSM. n = 3 experimental replicates per treatment condition from independent wells of a differentiation. Lines with error bars indicate mean ± SD. I.) Percentage of NKX2-1+ cells in the differentiated KOLF2 iPSC cell line, quantified by flow cytometry, at different concentrations of DSM. n = 3 experimental replicates per treatment condition from independent wells of a differentiation. Lines with error bars indicate mean ± SD. J.) Percentage of NKX2-1+ cells in the differentiated DD001 iPSC cell line, quantified by flow cytometry, at different concentrations of DSM. n = 3 experimental replicates per treatment condition from independent wells of a differentiation. Lines with error bars indicate mean ± SD.

### Levels of BMP signaling broadly change the transcriptional landscape of the developing gut tube endoderm

Having established the dose-dependent importance of BMP signaling on foregut lung competence, we next sought to understand the gene expression changes within DE cells in response to different levels of BMP activity. BU3-NGPT iPSCs were differentiated into DE (D3) and then treated with 0, 1 or 2 μM DSM for 72 hours (D6) (Figure 2A). All conditions were treated with 5μM SB during this window. Protein was extracted at both D3 and in the D6 treatment groups for western blot analysis of downstream BMP activity. We detected low levels of pSMAD1/5/9 at D3 that increase in the absence of exogenous BMP by D6 and are mitigated through treatment with BMP inhibitors (Figure 2B and 2C; Supplemental Figure 2A and 2B). These results support previously published sequencing analysis of D3 vs D6 endoderm (23). Lung competence of these samples was assessed on D13 and validated the BMP dose-dependent effects on subsequent lung specification, with NKX2-1 significantly decreased in both 0μM and 2μM conditions (Figure 2A). On D6, samples from the three treatment groups were harvested for bulk RNA-Seq. There were no gross morphological differences between treatment conditions, nor differences in total cell number (Supplemental Figure 2C and 2D). In a Principal Component Analysis (PCA) at D6, principal component (PC) 1 accounted for 77.5% of the variance and was explained by presence vs. absence of DSM treatment, whereas PC2 accounted for 6.6% of the variance and was defined by differences in the concentration of DSM treatment (Figure 2D). Despite only a three day treatment period, analysis revealed a broad number of differentially expressed genes (DEGs, 7554 total) between the three groups (Figure 2E). The majority of DEGs were shared between 1μM and 2μM conditions or enriched in a dose dependent fashion directly related to BMP level (Supplemental Figure 2E). As expected, there were significant differences in the expression of BMP pathway targets and signaling components between conditions at D6 (Figure 2F). Differential expression of BMP/SMAD1/5/9-target genes *ID2* and *GATA2* was validated by quantitative reverse transcription polymerase chain reaction (RT-qPCR) in repeat experiments (Supplemental Figure 2F and 2G). These results suggest that the levels of BMP signaling result in altered patterning and broad transcriptional changes in the developing gut tube.

**Figure 2.**
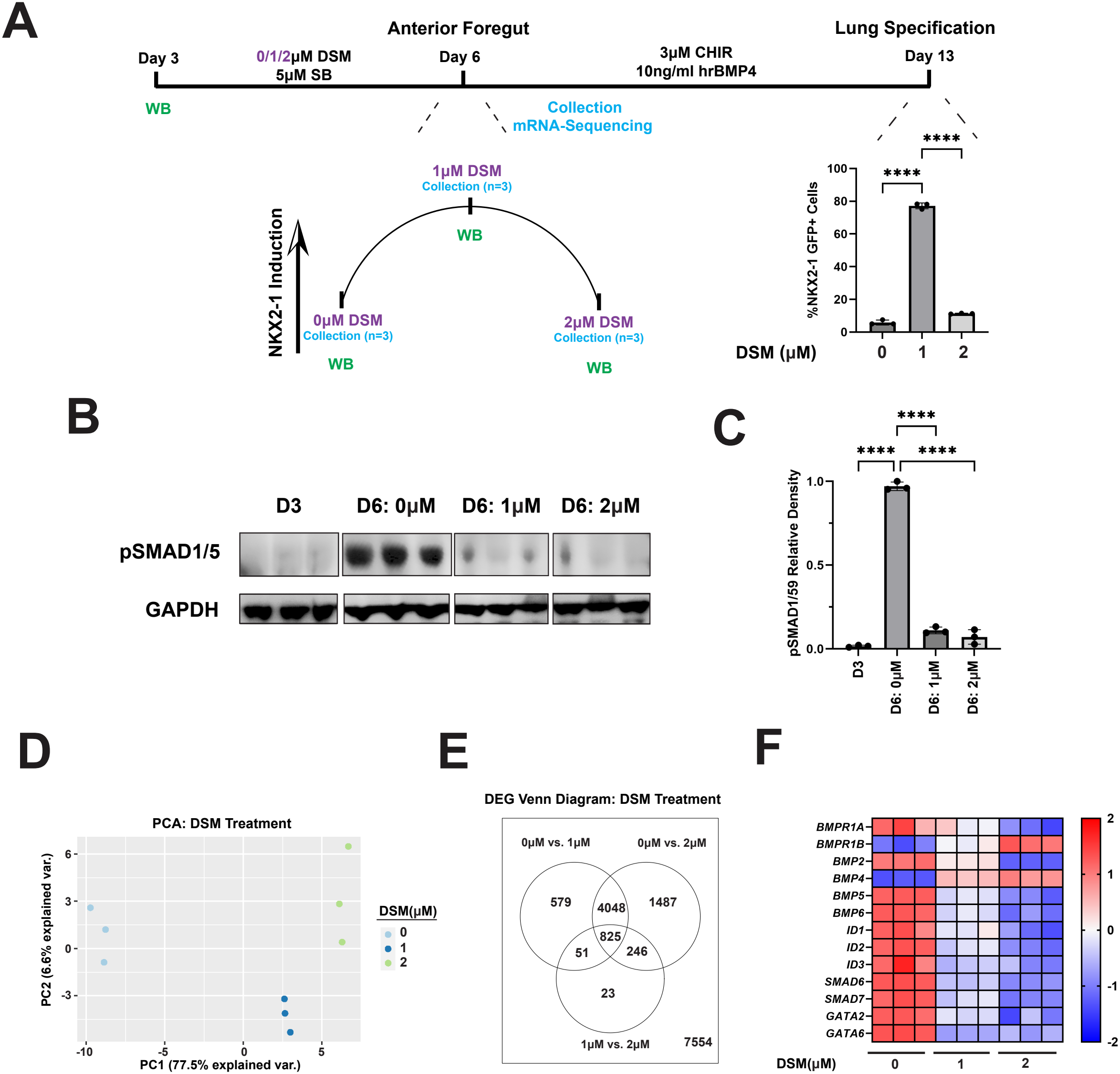
Levels of BMP dramatically affect the transcriptional profile of D6 foregut. A.) Schematic overview of iPSC directed differentiation, treated with different concentrations of DSM between D3 and D6 (0μM, 1μM and 2μM). All conditions treated with 5μM SB. D3 and D6 treatment groups were collected for western blot analysis. D6 samples were collected for RNA sequencing and NKX2-1^GFP+^ competence calculated by flow cytometry at day 13 from the same experiment. Arrow in the lower panel represent NKX2-1^GFP+^ competence of DSM treatment conditions. n = 3 experimental replicates from independent wells of a differentiation at respective time points. Lines with error bars indicate mean ± SD. B.) Western blot of pSMAD1/5/9 and GAPDH. n = 3 experimental replicates from independent wells of a differentiation at respective time points. C.) Relative protein expression from of pSMAD1/5/9 from 2B, normalized to GAPDH. Lines with error bars indicate mean ± SD (****=p<0.0001). D.) Principal component analysis (PCA) of global transcriptomes in DSM treatment groups shown in A. E.) Venn diagram of differentially expressed genes between the 0μM, 1μM and 2μm treatments. Denoted by false discovery rate (FDR) < 0.05. F.) Heatmap of the expression of select pathway components and known downstream targets of BMP signaling between groups. Scale = row-normalized log^2^ expression.

We next sought to investigate if different levels of BMP signaling during foregut patterning primed cells for different regional and organ fates. Based on prior studies, we assessed our RNA-Seq data at D6 for expression of canonical markers of posterior foregut, anterior foregut and pharyngeal pouch progenitors (31)(32)(33)(34)(35)(22). Consistent with previous published work, the 0 μM DSM condition was highly enriched for markers of posterior foregut whereas 1 and 2μM DSM conditions were enriched in anterior foregut and pharyngeal pouch markers in a dose-dependent manner (Figure 3A and 3B) (21). The expression levels of anterior foregut and pharyngeal pouch markers were inversely related to BMP signaling levels. We observed low reads and no significant differences in expression of key transcription factors PAX8 [Thyroid progenitor], HOXC6 [hindgut] or HOXB8 [hindgut], suggesting that progenitors for thyroid and small intestine and large intestine were rare or not present in any sample (Supplemental Figure 3A)(36)(37).

**Figure 3.**
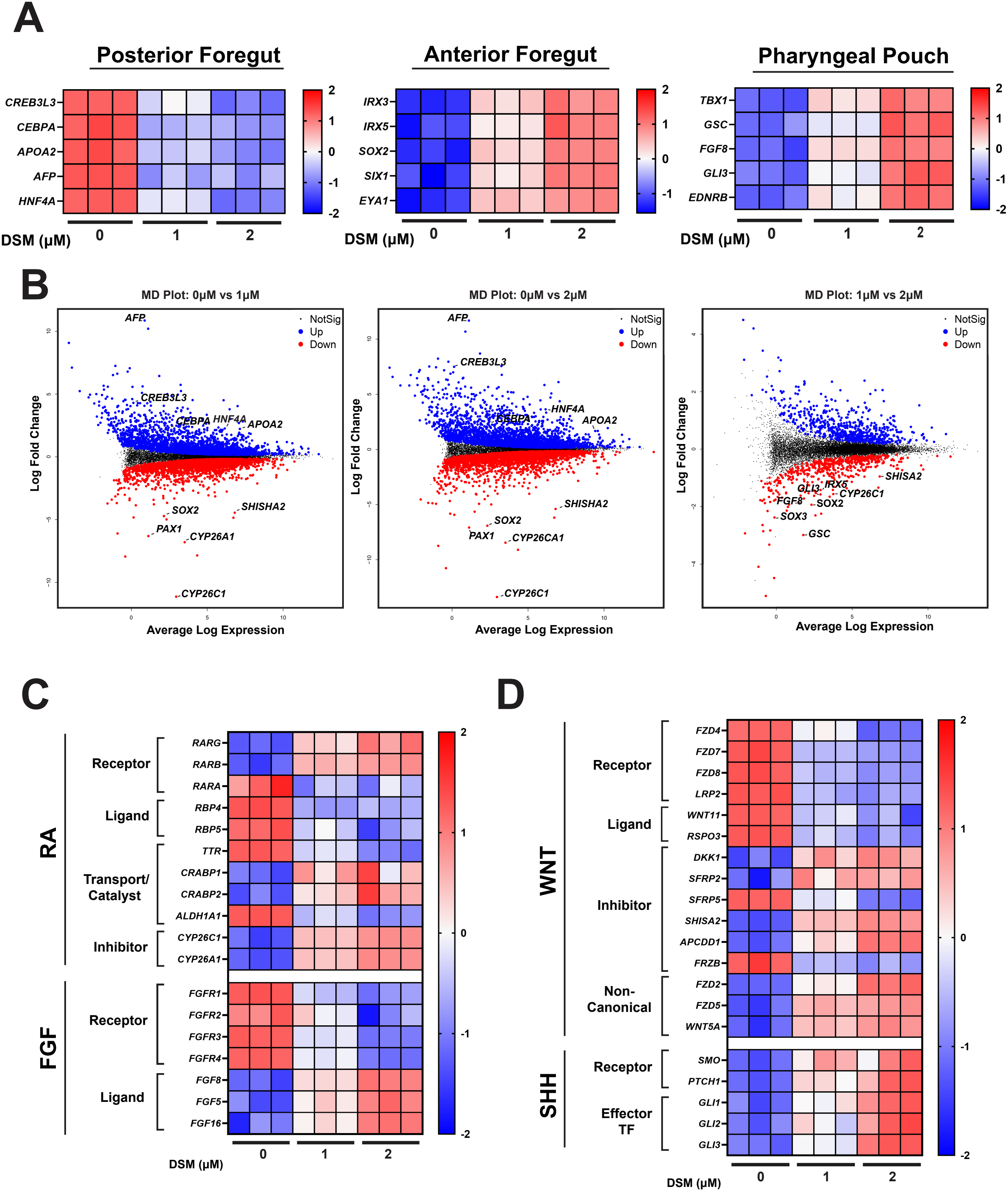
Decreasing levels of BMP enrich organ specific foregut markers in a posterior to anterior manner. A.) Heatmaps of differential expression of selected markers for posterior foregut, anterior foregut and pharyngeal pouch progenitors between 0μM, 1μM and 2μm DSM treatment groups at day 6 of directed differentiation to NKX2-1^GFP+^ lung progenitors. Scale = row-normalized log^2^ expression. B.) Annotated Mean-Difference (MD) plots showing differentially expressed genes between 0μM vs. 1μM, 0μM vs. 2μM and 1μM vs. 2μM groups respectively. Significant differential expression is denoted by FDR < 0.05. C.) Heatmap of differential expression of known components, targets and inhibitors of RA and FGF signaling pathways between DSM treatment groups. Scale = row-normalized log^2^ expression. D.) Heatmap of differential expression of known components and targets of the Wnt and SHH signaling pathways between DSM treatment groups. Scale = row-normalized log^2^ expression.

Given both the combinatorial and temporal nature of gut tube development, we posited that BMP may act in a concentration-specific manner to regulate other key developmental signaling pathways during early foregut patterning, priming cells to receive signals in subsequent patterning stages. Thus, we first conducted GSEA of Wnt, RA, FGF and SHH pathways (38)(39). The 0 μM DSM condition was significantly enriched for “BMP Pathway”, “Wnt Canonical Pathway” and “Retinol Metabolic Processes” compared to both DSM groups (Supplemental Figure 3B). Conversely the 2μM DSM condition was enriched for “Negative regulation of Wnt Signaling Pathway”, “Negative regulation of Retinoic Acid Signaling Pathway” and “Hedgehog GLI Pathway” (Supplemental Figure 3C). Additionally, we assessed the expression of selected components of these pathways of interest. RA inhibitors *CYP26C1* and *CYP26A1* were also amongst the top differentially expressed genes and exhibited a dose dependent increase related to BMP level and RA associated ligands, transporters and catalysts were upregulated in the 0μM group (Figure 3B and 3C). FGF ligand expression increased while receptor expression decreased with BMP signaling reduction (Figure 3B and 3C). We observed an increase in the expression of most Wnt ligands and receptors in 0μM DSM and conversely an increase in Wnt inhibitors in 1 and 2μM DSM conditions (Figure 3B and 3D). Interestingly markers of non-canonical Wnt signaling were enriched in both DSM groups (Figure 3D). Expression of SHH receptors and down-stream transcription factors *GLI1*, *2* and *3*, were enriched with stepwise reduction in BMP activity (Figure 3B and 3D). Gene expression patterns were confirmed by RT-qPCR in biologically independent experiments (Supplemental Figure 3D). Pathway analysis of top downregulated DEGs between 0 vs. 1 and 1 vs. 2 μM DSM treatments using ChIP-x Enrichment Analysis (ChEA) and Epigenetic Roadmap ChIP-Seq gene sets revealed significant enrichment for components of Polycomb Repressor Complex II (PRCII) and H3K27 methylation, suggesting changes in chromatin regulation (Supplemental Figure 3E) (40). In summary, in the absence of exogenous BMPs, different levels of endogenous BMP signaling within the early foregut endoderm result in rapid and broad gene expression changes to ligands, receptors, and downstream target genes of other important signaling pathways that coordinate foregut patterning. Overall, this data suggests a dose-dependent A-P effect of SMAD1/5/9 activity priming the foregut along the A-P axis prior to organ induction.

### BMP-dependent iPSC-foregut patterning corresponds with distinct in-vivo foregut fates

scRNA-Seq has provided the cellular resolution to greatly advance our understanding of the molecular programs that regulate organ domain patterning (41). We compared our findings from the aforementioned RNA-Seq experiment to a published scRNA-Seq dataset of murine gut tube domains at E8.75 from Nowotschin et al. (42). This time frame is complementary to D6 iPSC derived human foregut, as the presumptive lung region expresses foregut markers but has yet to induce NKX2-1 (28). We generated signatures of BMP positive and negative regulation using the top 250 differentially expressed genes between 0μM and 2μM conditions. We then calculated module scores between murine liver, lung and thymus domains (Figure 4A). The expression of positively and negatively regulated BMP-dependent genes was enriched in a graduated anterior to posterior manner, mirroring closely the pattern observed in our iPSC-derived gut tube (Figure 4B, 4C and 4D; Supplemental Figure 4A). For an unbiased assessment of BMP activity within the foregut, we utilized data from Stevens et al., where *Xenopus* foreguts were treated with the BMP inhibitor DMH1 during gut tube patterning and compared to untreated controls by RNA-Seq (6). Gene signatures were generated from top up- and down-regulated genes between treatment groups within the *Xenopus* foregut endoderm and applied to the murine foregut thymus, lung, and liver domains. The expression of BMP positive and negative modules conformed to the anticipated murine anterior to posterior pattern (Figure 4E and 4F). Finally, we conducted the inverse analysis between our human iPSC and murine foregut datasets. The top 50 DEGs enriched in murine thymus, liver and lung were applied to 0μM, 1μM and 2μM treatment groups from our RNA-Seq experiment. Data was projected as normalized lcmp between groups. A majority of genes enriched in the murine thymus and liver were expressed in a dose dependent manner corresponding with respective BMP signaling activity in human iPSC-derived samples (Figure 4G and 4H; Supplemental Figure 4B and 4C). Interestingly, genes enriched in the presumptive lung domain were not upregulated in the 1μM treatment group (Figure 4I; Supplemental Figure 4D). Lack of enrichment for the lung domain was not surprising given the absence of uniquely expressed genes in the 1μM group (Figure 2E).

**Figure 4.**
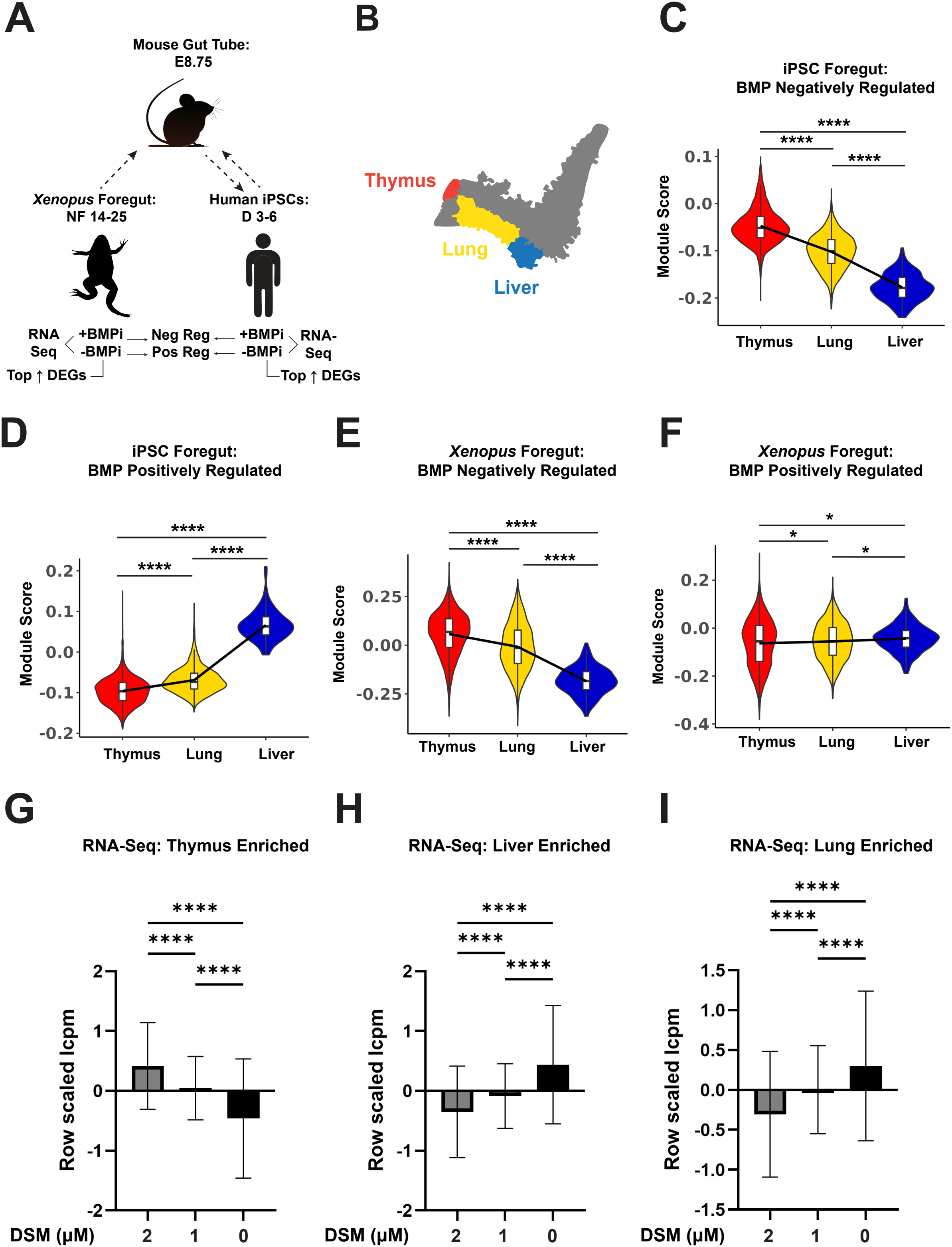
BMP positively and negatively regulated genes correspond with graduated enrichment of distinct in-vivo foregut fates. A.) Schematic of Experiment: Top DEGs between BMP inhibitor treated and untreated conditions in RNA-Seq datasets of human iPSC derived foregut (Figures 2-3) and *Xenopus* (6) foregut were used to generate signatures of BMP positive and negative regulation. Signatures were then applied to a scRNA-Seq data set of murine E8.75 gut tube (42). Gene signatures were also generated using top upregulated DEGs within the murine gut tube between prospective Thymus, Lung and Liver domains and their expression was assessed within 0μM, 1μM and 2μM treatment groups of the human iPSC derived foregut RNA-Seq data. B.) Visual representation of the force directed graph of E8.75 murine gut tube scRNA-Seq highlighting selected domains. Adapted from Nowotschin et al. C.) Violin plot depicting BMP negative regulation signature applied to E8.75 murine liver, lung and thymus domains. Signature generated from iPSC derived foregut using the top 250 upregulated genes between 2μM vs. 0μM groups (****=p<0.0001). D.) Violin plot depicting BMP positive regulation signature. Signature generated from iPSC derived foregut using the top 250 upregulated genes between 0μM vs. 2μM groups (****=p<0.0001). E.) Violin plot depicting BMP negative regulation signature. Signature generated from xenopus using genes enriched in DMH1 treated foregut vs. untreated control (****=p<0.0001). F.) Violin plot depicting BMP positive regulation signature. Signature generated from xenopus using genes enriched in untreated control foregut vs. DMH1 treated (*=p<0.05). G.) Mean row-normalized log^2^ expression of top 50 genes enriched in murine thymus vs. lung/liver applied to RNA-Seq data of D6 iPSC derived foregut treated with 0μM, 1μM and 2μM DSM (****=p<0.0001). H.) Mean row-normalized log^2^ expression of top 50 genes enriched in murine liver vs. lung/thymus (****=p<0.0001). I.) Mean row-normalized log^2^ expression of top 50 genes enriched in murine lung vs. thymus/liver (****=p<0.0001).

### Early BMP levels contribute to foregut lineage commitment in Xenopus foregut explants

To test the hypothesis that different levels of BMP alter the competence of the foregut into distinct domains in primary embryonic tissue, we employed the established ex-vivo model of *Xenopus* development. Foregut endoderm was dissected from NF15 stage *Xenopus* embryos and treated with either vehicle, 0.1μM (“low”) or 1.0μM (“high”) of BMP inhibitor DMH1 for 16hrs (RA was added to all groups to maintain foregut competence as previously reported (43) (Figure 5A). At NF25, explants were then cultured in a Wnt activator (BIO) and BMP4 to induce foregut lineages and assayed for marker gene expression 48 hours later at NF38 by In situ hybridization (ISH) and RT-qPCR (Figure 5A). As in our iPSC-derived foregut, intermediate levels of BMP (0.1μM DMH1) resulted in an expansion of respiratory domain markers *s*ftp-c and *nkx2.1*, while complete repression of BMP (1.0μM DMH1) resulted in the near complete loss of respiratory identity (Figure 5B and 5C; Supplemental Figure 5A). Conversely, foregut explants treated with 1.0μM DMH1 demonstrated a significant increase in pharyngeal markers *pax9* and *tbx1* at the expense of respiratory identity (Figure 5B and 5C). As expected, increasing levels of DMH1 also resulted in a loss of liver identity denoted by a significant decrease of liver markers *hhex, gata4 and gata6* (Figure 5B and 5C; Supplemental Figure 5A). Taken together, these results validate findings in iPSCs and demonstrates the role of BMP signaling in primary embryonic tissue to prime the early foregut into regionally specific and distinct endodermal organ fates.

**Figure 5.**
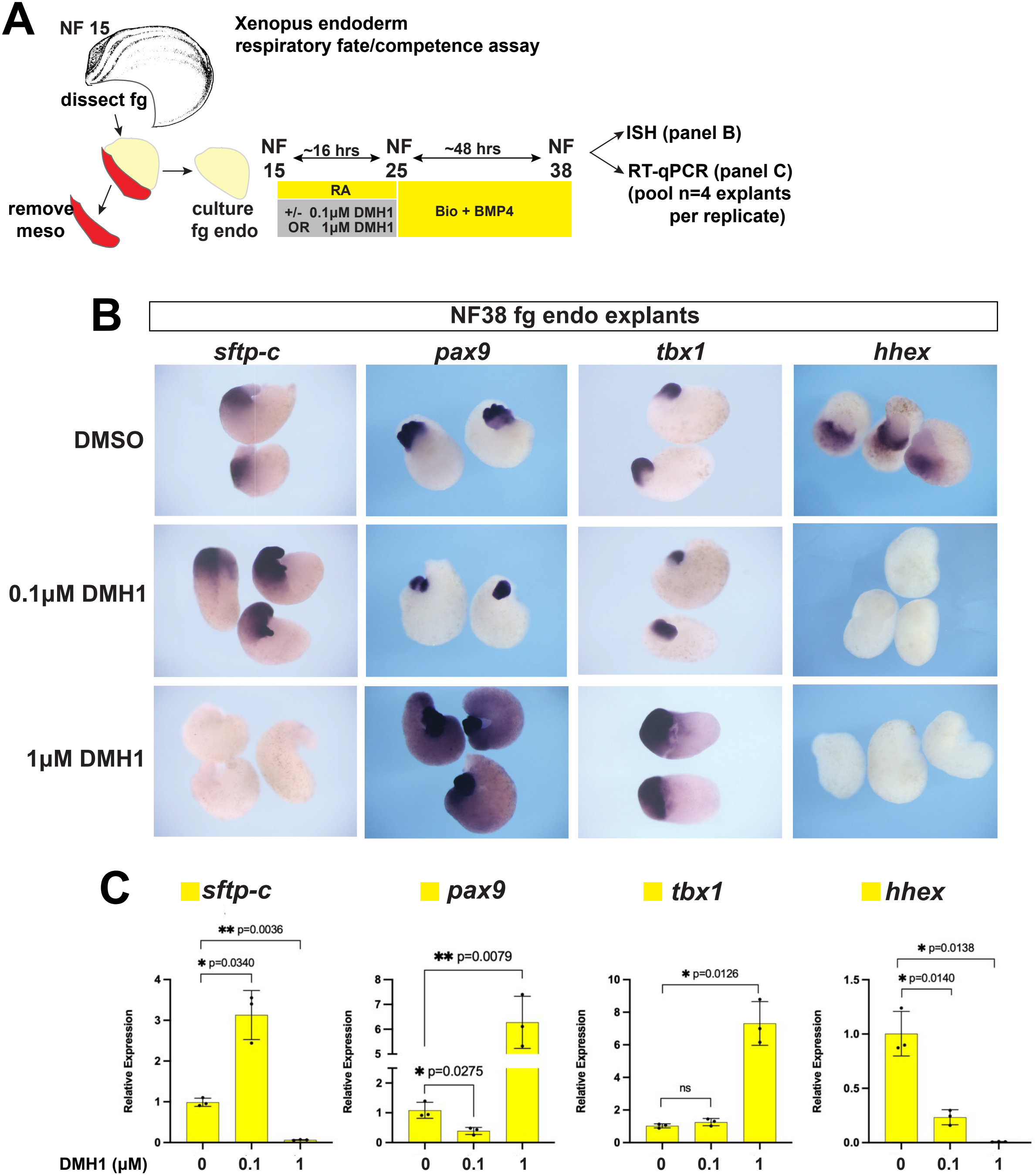
Level specific BMP signaling exerts influence on organ domain commitment in Xenopus foregut explants. A.) Schematic of experiment: Foregut explants were dissected from NF15 xenopus embryos and either untreated (DMSO) or dosed with 0.1μM or 1.0μM of BMP inhibitor DMH1 for 16 hrs. At NF25 explants were supplement with BIO + BMP4 for 48 hrs and collected for analysis by ISH and RT-qPCR. B.) ISH of NF38 foregut explants for respiratory (sftp-c), pharyngeal (pax9, tbx1) and posterior foregut (hhex) markers treated with different doses of DMH1. N=2-3 explants per group C.) RT-qPCR validation of mRNA expression levels of genes from figure 5B in NF38 foregut explants. N=4 explants per replicate. Fold change is 2^−ΔΔCt^ normalized to untreated (DMSO) samples (*p=<0.05, **=p<0.01, ***=p<0.001, ****=p<0.0001).

## Discussion

Gut tube patterning is achieved through dynamic reiterative temporal and spatial signals between epithelium and mesenchyme that create discrete local levels of combinations of signaling pathways that precisely establish organ domains. Here we employ a synergistic approach, leveraging the human iPSC directed differentiation platform and established animal models to better understand early foregut patterning. iPSC-directed differentiations can be overly reductionist in their recapitulation of development, yet they are amenable to precisely manipulate signaling pathways and adopt less biased approaches to design, analyze, and interpret experiments, such as DOE, to detect subtle biological effects. We applied DOE to gain a better understanding of the dose-dependent effects of TGF-β and BMP on early foregut patterning. We report that dose-dependent BMP signaling, and not TGF-β, within the early foregut results in pre-patterning to discrete organ domains along the A-P axis. A stronger concentration of BMP inhibition at the foregut stage results in pharyngeal programs at the expense of both liver and lung commitment while intermediate levels of BMP activity restrict liver specification and prime cells towards respiratory identity. Our data also shows BMP activity in the foregut endoderm modulates the activity of other signaling pathways including RA, SHH, FGF and Wnt, and hence impact combinatorial signaling during “early” and subsequent “late” stages of gut tube specification. Overall, these results demonstrate that during early foregut development, a decreasing level of BMP signaling directs patterning of the foregut endoderm in a posterior to anterior manner.

Prior work using the human iPSC directed differentiation platform concluded that after definitive endoderm induction, inhibition of the combination of BMP and TGF-β synergistically patterned the endoderm anteriorly and repressed hindgut fates (21). BMP and TGF-β inhibitors are now used in many lung directed differentiation protocols (23)(24)(25)(44). However, others have derived lung epithelial progenitors using protocols that rely on BMP inhibition only (11). We demonstrate that BMP inhibition plays a crucial and nuanced role during early foregut patterning and that TGF-β inhibition appears to be dispensable for the foregut lineages we assessed.

It is well established that BMP is required initially to define the foregut vs. hindgut domains along with other signaling pathways (9)(12). BMP receptors are expressed in the endoderm and the hindgut receives BMP ligands while the foregut receives BMP inhibitors (45)(46)(47)(48). Subsequently, a more nuanced role for BMP within the foregut is suggested by studies in Xenopus, which identify a dorsoventral, and predict an A-P, gradient of BMP inhibition (4). After the foregut domain is established, BMP in the ventral endoderm is required for subsequent liver and lung specification while restricting dorsal lineages, consistent with a dorso-ventral (D-V) SMAD1/5/9 gradient (13)(43). We demonstrate using the human iPSC platform, a dose-dependent effect of BMP inhibition in the early foregut on patterning from posterior (liver) to anterior (pharynx) with intermediate levels of BMP required for subsequent lung competence. This builds on prior work in establishing the importance of A-P levels of BMP signaling within the foregut, consistent with a gradient.

We identified thousands of differentially expressed genes in response to BMP inhibition during foregut patterning including changes in relevant transcription factors (e.g. *TBX1*, *SOX2*, *PAX1*) and signaling pathway members (Wnt, SHH, FGF, and RA). Pathway analysis predicted differences in PRCII and H3K27 methylation suggesting chromatin remodeling. How does BMP via SMAD1/5/9 exert these patterning effects on the foregut? These changes could result from direct genomic binding of SMAD1/5/9 to activate or repress gene expression of key lineage transcription factors, signaling pathway components for reciprocal signaling, and modulators of chromatin (49)(20). Indirect mechanisms via SMAD1/5/9 interactions with other transcription factors, co-activators, and co-repressors likely also regulate gene expression (50)(51). Work in *Xenopus* determined SMAD1 has thousands of DNA binding domains and regulates hundreds of gene targets in the foregut endoderm in coordination with β-catenin, the effector of Wnt signaling, offering insights into the mechanisms of dose-dependent, combinatorial signaling pathways driving diverse genetic programs (6). SMAD1 appears to play a predominantly repressive role in the foregut at this timepoint, compared to the hindgut where it maintains the expression of key lineage transcription factors. Our data also demonstrates that BMP receptor and ligand expression changes in the context of BMP modulation. In the absence of exogenous BMP between day 3 to 6, the endoderm upregulated *BMPR1A* and several BMP ligands (including *BMP2*, *BMP5*, and *BMP6*) whereas BMP inhibition significantly downregulated the expression of these targets. In the presence of BMP inhibition, *BMPR1B* and *BMP4* were upregulated. The lung competent foregut endoderm from the intermediate dose of BMP inhibition had expression of both *BMPR1A* and *BMP4*, required for lung specification (13). Together, these data suggest that during early foregut patterning, BMP signaling has a significant biological effect on the molecular program of cells with evidence for patterning these cells along an A-P axis, activating and repressing key transcription factors, regulating expression of BMP pathway components, and priming cells for specific organ competence and successive patterning steps.

We confirmed that BMP levels in the early foregut were responsible for pre-patterning in a number of ways. First, lung competence in the iPSC differentiation was significantly altered by different BMP levels during foregut patterning. Second, using mouse scRNA-Seq of E8.75 foregut we identified an A-P pattern of BMP-negatively regulated genes within prospective thymus, lung, and liver domains. Using the same scRNA-Seq dataset, we determined that the iPSC-foregut populations generated in 0, 1, or 2μM of DSM were most similar to liver, lung, and thymic domains, respectively, suggesting pre-patterning toward these organs. Finally, in the *Xenopus* model we confirmed that different levels of BMP activity altered foregut competence, with high levels of BMP inhibition expanding the pharyngeal domain at the expense of liver and lung, while intermediate levels expanded the lung domain.

Much progress has been made in the directed differentiation of iPSCs into a variety of tissue-specific cell types for applications ranging from in vitro disease modeling to clinical trials of organ regeneration. Despite these considerable achievements, many iPSC directed differentiation protocols to generate cell types are inefficient and generate cells that are less mature than their primary adult counterparts (52)(53). Our results indicate that the early patterning stages of the foregut endoderm are essential for generating cells that are competent to subsequently respond to lineage specifying factors, and the nuanced role, timing, and combination of signaling pathway modulation was not yet optimized for endodermal lung competence. We anticipate this is broadly relevant to most directed differentiation protocols and reflects the difficulty in testing a multitude of variables including the timing, duration, concentration, and combination of growth factors/inhibitors to precisely and reiteratively pattern cells. DOE is routinely used in the bioengineering field where multiple variables are tested in order to identify the important few and their potential interactions or to perform process optimization and yet is rarely applied to refine directed differentiation protocols (54). Our approach highlights the potential of DOE methodologies to enable more efficient and productive multifactorial screens to advance iPSC directed differentiation strategies.

In summary, we demonstrate that after foregut specification, different levels of BMP signaling prime competence to prospective foregut domains along an A-P axis, implicating a signaling gradient in vivo. We identified optimized BMP inhibition levels for lung competence that significantly improve subsequent lung specification in both human iPSC and *Xenopus* model systems. This study highlights the complexity of developmental patterning including the interactions of different signaling gradients and the temporal opposing effects of signaling pathways on lineage commitment where signaling pathways that are suppressed during one developmental stage are frequently required in subsequent steps, often mere hours apart (55). Our findings provide a framework for improving iPSC directed differentiation strategies to study developmental patterning stages and ultimately improve the fidelity of the cell types generated.

**Supplemental Figure 1.**
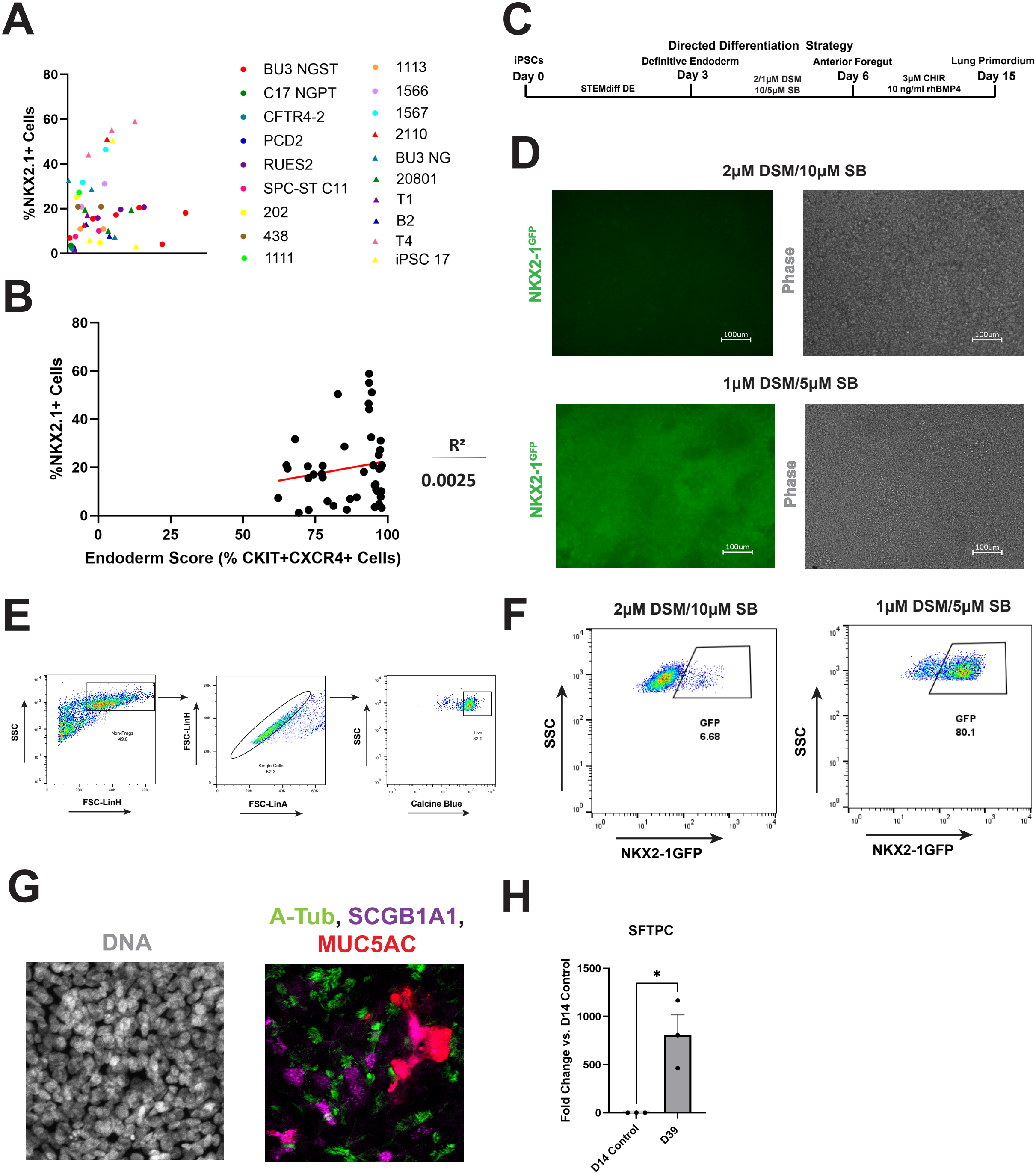
Reduced BMP and TGF-β inhibition augments lung progenitor specification. A.) Plot depicting the percentage of NKX2-1+ lung progenitors present in iPSC directed differentiations across 18 iPSC lines and 43 biologically independent differentiations. B.) Plot depicting the % of DE (based on dual expression of endodermal marker genes CKIT and CXCR4) and subsequent NKX2-1 percentage from iPSC directed differentiations in Supplemental Figure 1A. C.) Schematic overview of directed differentiation strategy of BU3 NGPT iPSCs to NKX2-1^GFP+^ lung progenitors. n = 3 experimental replicates from independent wells of from 2 biologically independent differentiations for each condition (1μM DSM/5μM SB or 2μM DSM/10μM SB). D.) Phase contrast and fluorescence live cell micrographs of BU3 NGPT iPSCs at day 15 of directed differentiation to NKX2-1^GFP+^ lung progenitors after treatment with either 1μM DSM/5μM SB or 2μM DSM/10μM SB. Scale bar = 100μm. E.) Gating strategy to isolate non-fragmented, singlet and live cells for assessment of NKX2-1^GFP+^ expression. F.) Representative flow cytometry plots of NKX2-1^GFP+^ expression between treatment groups at day 15. G.) Immunostaining of iPSC derived airway epithelium generated from lung progenitors derived in using the differentiation strategy described in Figure 1B (using 1uM DSM and 5uM SB during D3-6). Cells are stained for DNA (Hoechst), Ciliated cell marker A-Tub and Secretory cell markers SCGB1A1 and MUC5AC. H.) RT-qPCR validation of mRNA expression levels of Alveolar Type 2 cell marker *SFTPC*. Fold change is 2^−ΔΔCt^ normalized to NKX2-1 lung progenitors collected at D14 from the same differentiation (*=p<0.05).

**Supplemental Figure 2.**
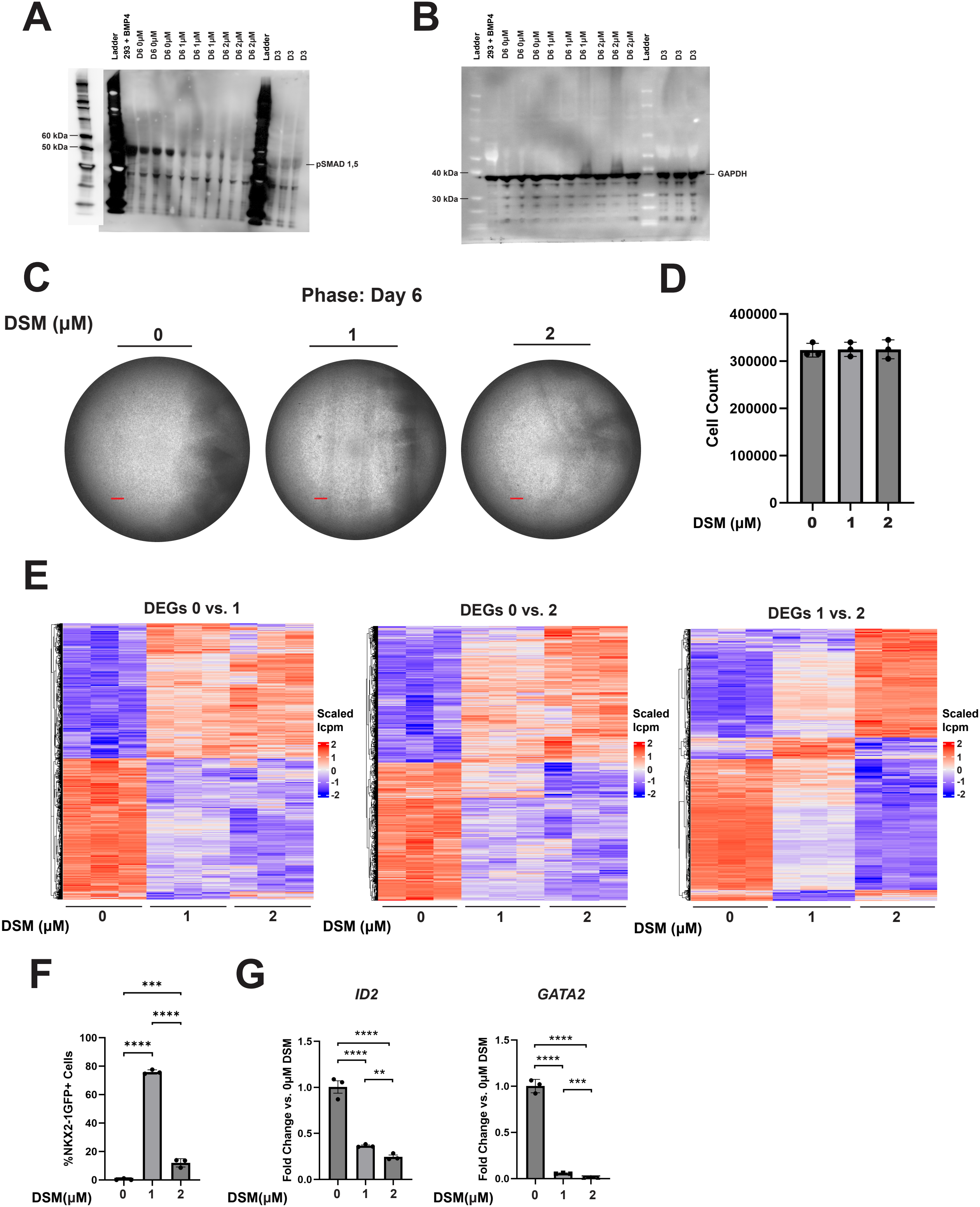
Dose dependent BMP signaling exerts broad effects on the transcriptional profile of D6 foregut. A.) Original western blot of pSMAD1/5/9 as depicted in Figure 2B. FG293 cells treated with 50ng/ml BMP4 served as a positive control. B.) Original western blot of GAPDH as depicted in Figure 2B. C.) Phase contrast live cell micrographs of BU3 NGPT iPSCs at day 6 of directed differentiation to NKX2-1^GFP+^ lung progenitors after treatment with either 0μM, 1μM or 2μM DSM (all conditions treated with 5μM SB). Scale bar = 500μm. D.) Cell counts of conditions shown in Figure 2A at day 6 of directed differentiation. n = 3 experimental replicates from independent wells of a differentiation. Lines with error bars indicate mean ± SD. E.) Global upregulated and downregulated genes between treatment groups (0μM vs. 1μM, 0μM vs. 2μM, 1μM vs. 2μM). Scale = row-normalized log^2^ expression. Filtered by FDR < 0.05. F.) Percentage of NKX2-1^GFP+^ cells in differentiated BU3 NGPT iPSCs, quantified by flow cytometry on day 13 between treatment groups in a biologically independent experiment, identical to that described in Figure 2A. Lines with error bars indicate mean ± SD. G.) RT-qPCR validation of mRNA expression levels of BMP pathway markers *ID2* and *GATA2*. Compared between treatment groups in day 6 differentiated BU3 NGPT iPSCs for the biologically independent experiment described in Figure F. Fold change is 2^−ΔΔCt^ normalized to 2μM condition (**=p<0.01, ***=p<0.001, ****=p<0.0001).

**Supplemental Figure 3.**
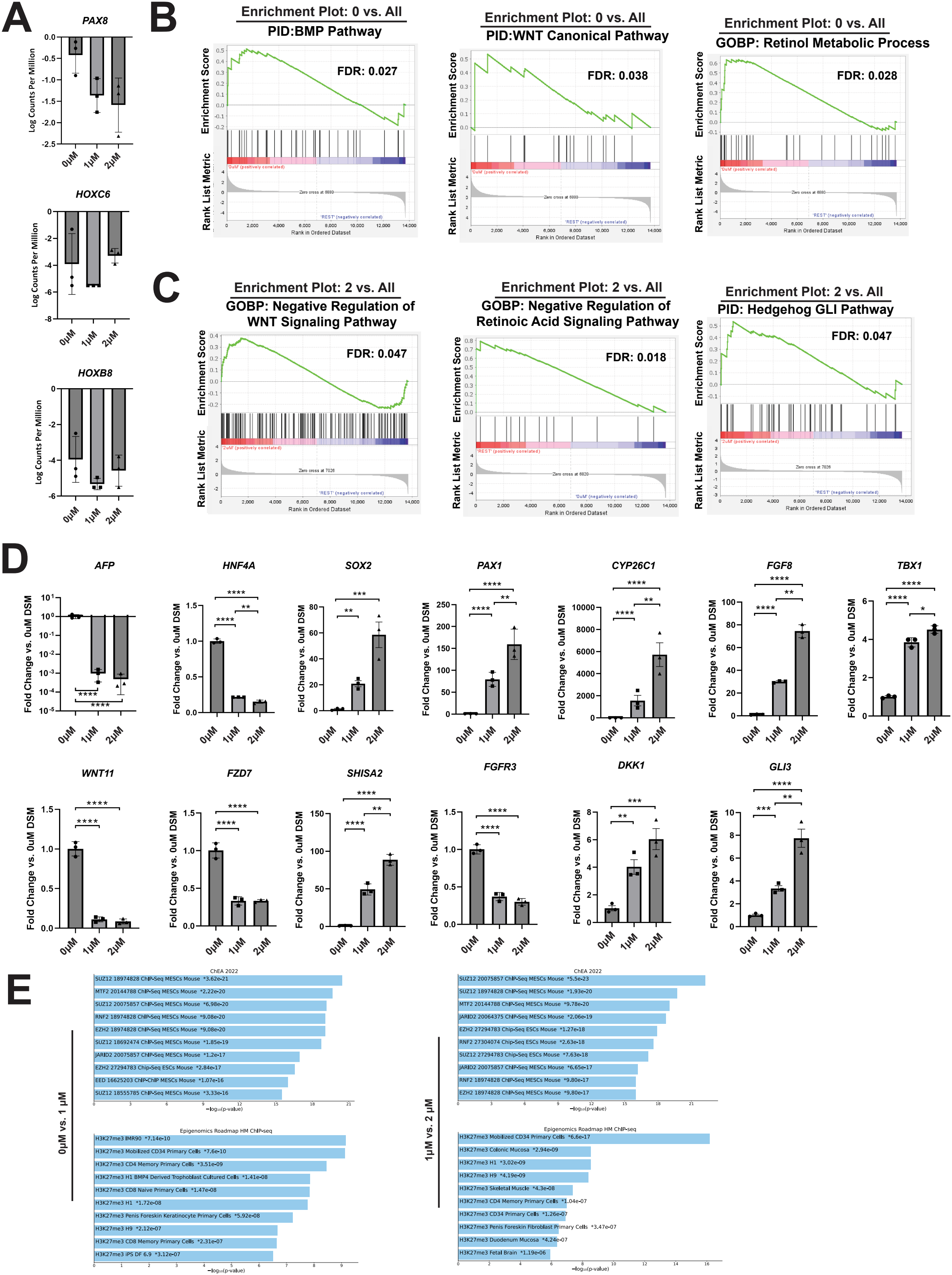
Levels of BMP effect other key developmental signaling pathways in a dose dependent manner. A.) Log counts per million of key thyroid transcription factor *PAX8* and intestinal transcription factors *HOXC6* and *HOXB8* between DSM treatment groups from the RNA-Seq experiment described in Figure 2A. B.) GSEA depicting significant enrichment of the 0μM condition for markers of Wnt signaling, BMP signaling and retinol metabolic processes. Significant differential expression is denoted FDR < 0.05. C.) GSEA depicting significant enrichment of the 2μM condition for markers of negative regulation of Wnt signaling, negative regulation of BMP signaling and SHH signaling. Significant differential expression is denoted FDR < 0.05. D.) RT-qPCR validation of mRNA expression levels at D6 for selected genes from Figures 3A-3C in the biologically independent experiment described in Supplemental Figure 2F. Fold change is 2−ΔΔCt normalized to 0μM condition (*p=<0.05, **=p<0.01, ***=p<0.001, ****=p<0.0001). E.) Pathway analysis of top 100 downregulated DEGs between 0μM vs. 1 μM and 1μM vs. 2 μM DSM treatments using ChEA and Epigenetic Roadmap ChIP-Seq gene sets. Analysis carried out using Enrichr (56)(57).

**Supplemental Figure 4.**
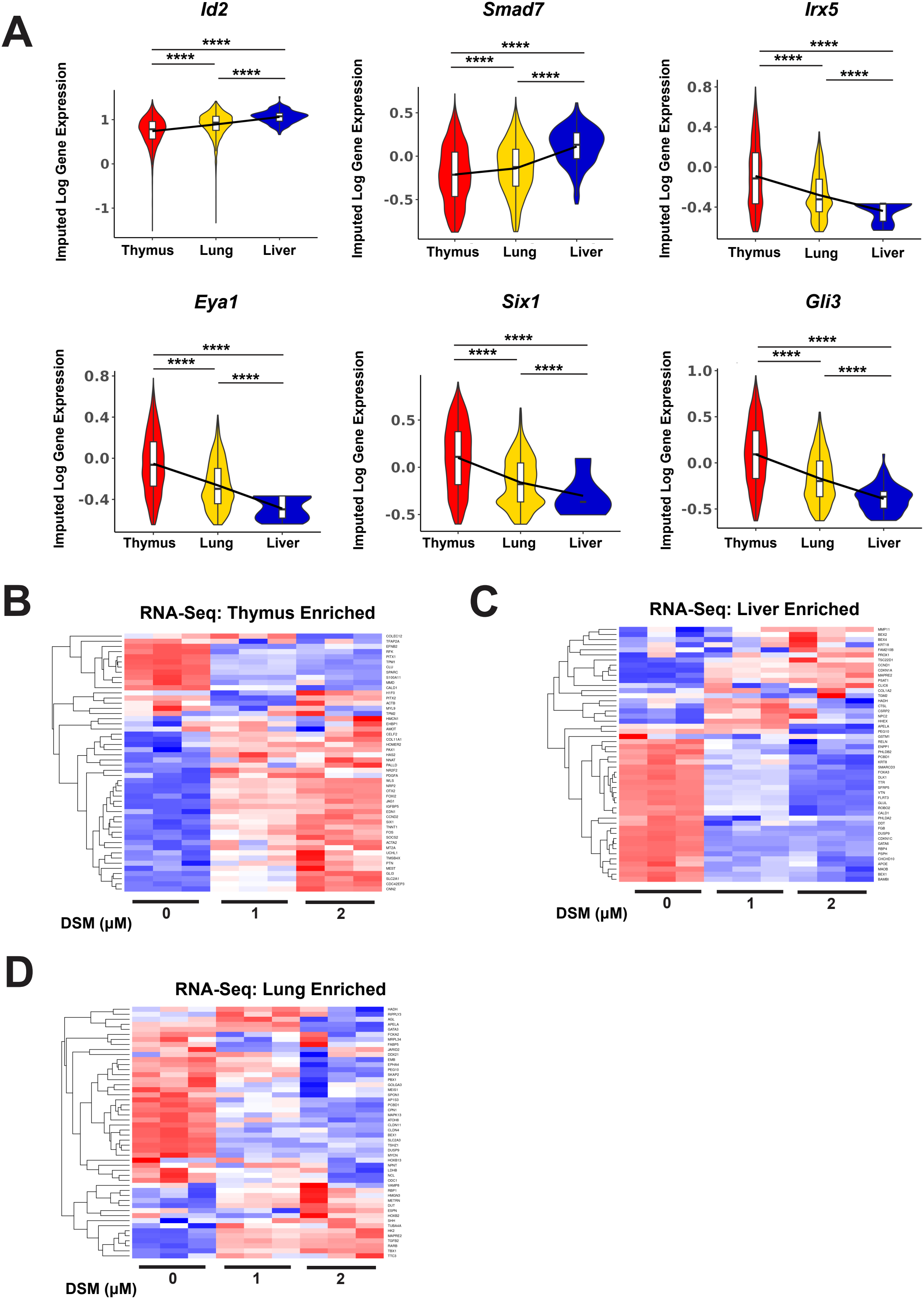
BMP positively and negatively regulated genes denote posterior and anterior murine foregut fates in a graduated pattern. A.) Violin plots depicting gene expression of selected markers (from Figure 4C and 4D) of BMP regulated genes within presumptive liver, lung and thymus domains of an E8.75 mouse gut tube (****=p<0.0001). B.) Heatmap of top 50 genes enriched in murine thymus vs. lung/liver applied to RNA-Seq data of D6 iPSC derived foregut treated with 0μM, 1μM and 2μM DSM. Scale = row-normalized log^2^ expression. C.) Heatmap of top 50 genes enriched in murine liver vs. lung/thymus. Scale = row-normalized log^2^ expression. D.) Heatmap of top 50 genes enriched in murine lung vs. thymus/liver. Scale = row-normalized log^2^ expression.

**Supplemental Figure 5.**
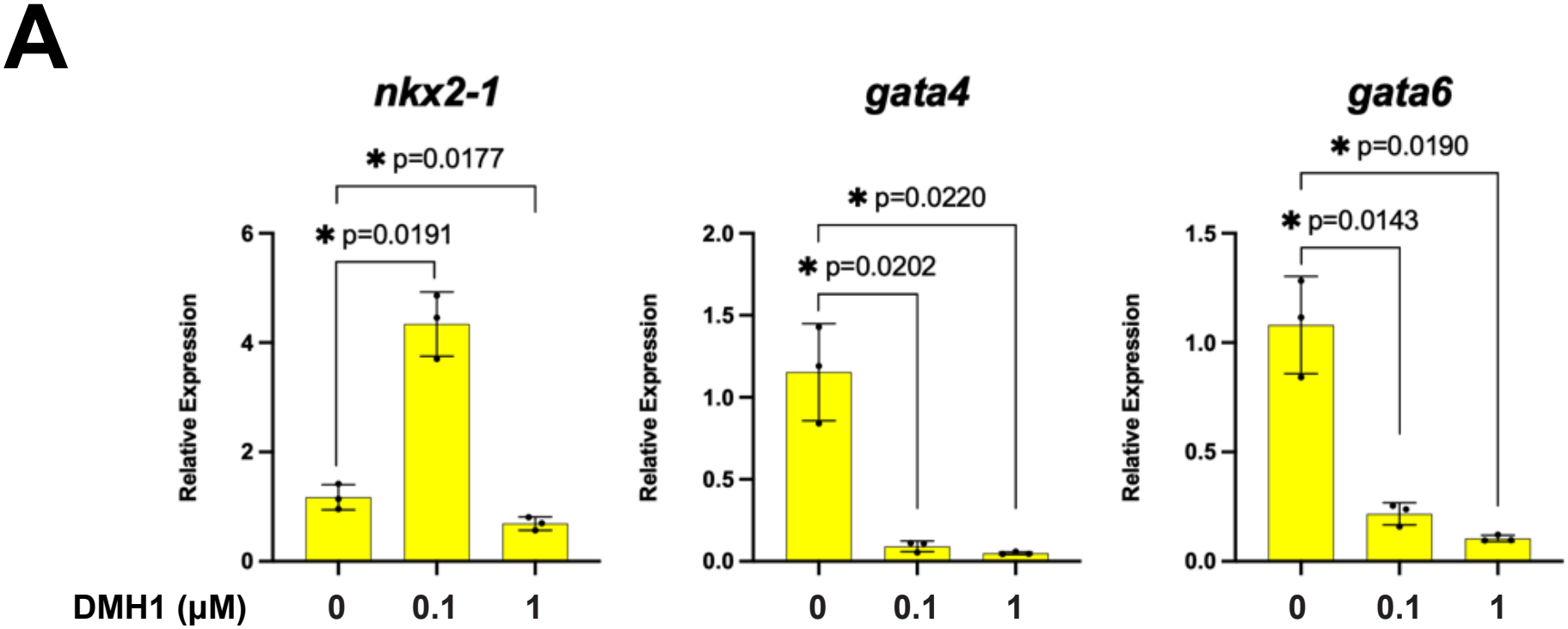
BMP drives the expression of organ domain markers in a level anterior to posterior fashion. A.) RT-qPCR analysis of mRNA expression levels for lung progenitor marker *nkx2.1*, early liver markers *gata4* and *gata6* in NF38 foregut explants. N=4 explants per replicate. Fold change is 2^−ΔΔCt^ normalized to untreated (DMSO) samples (*p=<0.05)

## Methods

### Human PSC maintenance

iPSCs were maintained in feeder-free conditions on Matrigel (Corning, 354277) in Stemflex media (Thermo Fisher A3349401) and passaged with Gentle Cell Dissociation Reagent (Stem Cell Technologies 100-0485). iPSCs used were between passage 19-30 and expanded a maximum of 5 passages for experiments used in this publication. Reprogramming was performed using a polycistronic lentiviral vector (EF1a-hSTEMCCA4 loxp) (BU3) or Sendai virus (C17, DD001, KOLF2). All iPSC lines have been thoroughly characterized in previous publications (23)(58)(24)(59). For additional cell line details, please see https://stemcellbank.bu.edu/Catalog/Item/Home.

### Human iPSC directed differentiation

The strategy used to differentiate iPSCs to early gut tube cells and endodermal organ progenitors is based on previously described approaches (23). iPSCs were dissociated with Gentle Cell Dissociation Reagent and passed as single cells onto hES-qualified Matrigel-coated (Corning, 354277) tissue culture plates (Corning 3548) at a density of 2 x 10^5^ cells per cm^2^. Definitive endoderm was induced using the StemDiff Definitive Endoderm kit (Stem Cell Technologies 05110) for 72 hours. Media was then changed to a complete serum free differentiation medium (cSFDM) consisting of a base medium of IMDM (Thermo Fisher 12440053) and Ham’s F12 (Thermo Fisher 11765054) with B27 Supplement (without Retinoic Acid) (Thermo Fisher, 17504044), N2 Supplement (Thermo Fisher, 17502048), Bovine Serum Albumin Fraction V (Thermo Fisher 15260037), monothioglycerol (Sigma M6145), Glutamax (Thermo Fisher 35050061), ascorbic acid (Sigma A92902-25G), and antibiotics. To induce anterior foregut, cSFDM was supplemented with SB (Tocris 1614) and DSM (Stemgent 04-0024) for 72 hours at the doses indicated. The concentration of DSM was adjusted for respective experiments. After anteriorization, to induce NKX2-1 lung progenitors, media was changed to cSFDM with 3μM CHIR (Tocris 4423) and 10ng/ml human recombinant BMP4 (R&D 314-BP) for 7-9 days. Subsequent directed differentiations to proximal and distal lung lineages were carried out in identical fashion to previously published strategies described in Hawkins et al. and Jacob et al. respectively (24)(60).

### Live Cell Imaging

Phase and fluorescent live cell imaging was conducted using a Keyence BZ-X700 fluorescence microscope. Post processing was carried out using FIJI software.

### Design of Experiment (DOE)

Design Expert 9 software (Stat-Ease Inc) was used to design parameters, analyze data, and generate graphs. A randomized full factorial experiment (I-optimal) with 7 levels for each factor (DSM and SB) was used to generate experimental runs.

### RT-qPCR

RNA extraction was achieved by lysing cells in QIAzol (Qiagen 79306) and processing samples with the RNeasy Mini kit (Qiagen 74104), with DNA digestion. RNA was reverse transcribed to cDNA using the TaqMan Fast Universal PCR mastermix (Applied Biosystems 4352042). Samples were analyzed using TaqMan probes (Applied Biosystems) on the QuantStudio™ 7 Flex Real-Time PCR System (Thermo Fisher). Relative gene expression was calculated using the 2(−ΔΔCT) method as fold change in 18S-normalized gene expression over baseline. Baseline was defined as fold change = 1. A cycle number of 40 was assigned in instances where the CT value was undetected to allow for calculation of fold changes.

### Flow cytometry

The strategy used to dissociate cells has been adapted from previous publications (23). At approximately day 15 cells were harvested by incubation with 0.05% Trypsin-EDTA (Thermo Fisher 25300054) for 10-15 min at 37°C. Trypsin was neutralized and cells were washed with medium containing 10% fetal bovine serum (FBS, Thermo Fisher 16141079). Harvested cells were spun at 300 g for 5 min. For iPSC lines with a fluorescent reporter for NKX2-1, cells were resuspended in a buffer (FACS buffer) containing Hank’s Balanced Salt Solution (Thermo Fisher J67575-K2), 2% FBS, 25mM HEPES (Thermo Fisher 15630080) and 2mM EDTA (Thermo Fisher 15575020) supplemented with 10μM Y-27632 (Tocris 1254) and stained with calcein blue AM (Thermo Fisher C1429) for live cell selection during flow cytometry. For lines without a reporter intracellular staining was carried out as previously described (23), cells were stained with the Invitrogen™LIVE/DEAD™ Fixable Near-IR Dead Cell Stain Kit (Thermo Fisher L10119) and fixed with 4% paraformaldehyde. Cells were then stained with an antibody for NKX2-1 (Abcam ab76013) and resuspended in FACS buffer. For these flow experiments, reporter expression or fluorochrome-conjugated primary antibodies were detected using a Stratedigm S1000 EXi (Stratedigm Inc) or MoFlo Astrios (Beckman Coulter) at Boston University Medical Center. The FlowJo software package (BD biosciences) was utilized for subsequent analysis.

### Western Blot

Cells were lysed in a buffer containing protease and phosphatase inhibitors (Thermo, 78440). Protein lysates were analyzed by immunoblotting with anti-pSMAD1/5/9 (Ser465/467) (Cell Signaling Technology, 13820) and anti-GAPH (Cell Signaling Technology, 3683S) using an ImageQuant LAS-4000. As a positive control for pSMAD1/5/9, 293 cells were treated with 50ng/ml human recombinant BMP4 (R&D 314-BP) for 2 hours prior to protein extraction. Relative expression was quantified in FIJI and expression of pSMAD1/5/9 was normalized to GAPDH controls.

### Bulk RNA-Seq analysis of day 15 iPSC-derived lung progenitors

At D6 of the directed differentiation samples were dissociated using Gentle Cell Dissociation Reagent (Stem Cell Technologies 100-0485) for 10 minutes at room temperature. RNA was extracted using the protocol as described above. Library preparation and sequencing were carried out in the Microarray and Sequencing Resource Core Facility at Boston University Medical Center. Libraries were generated using the NEBNext Ultra II RNA kit and sequenced on an Illumina NextSeq 2000 Next Generation Sequencer (P2 flow cell, 100 cycles). The average sample had a mean of 62M reads (ranging from 57M to 72M depending on the library).

The quality of the raw data was assessed using FastQC v.0.11.7 (61). The sequence reads were aligned to the GRCh37 reference with GFP and tdTomato markers using STAR v.2.6 (62). Counts per gene were summarized using the featureCounts function from the subread package (63). The edgeR package (64) was used to import, organize, filter and normalize the counts and the matrix of counts per gene per sample was then analyzed using the limma/voom normalization method (65). Genes were filtered based on the standard edgeR filtration method using the default parameters for the “filterByExpr” function. After exploratory data analysis with Principal Component Analysis (PCA), contrasts for differential expression testing were done for each DSM concentration. Differential expression testing was also conducted to compare the gene expression between the two DSM concentration and to investigate the dose specific effects. The limma package (65) with its voom method, namely, linear modelling and empirical Bayes moderation was used to test differential expression (moderate t-test). P-values were adjusted for multiple testing using Benjamini-Hochberg correction (false discovery rate-adjusted p-value; FDR). Differentially expressed genes for each comparison were visualized using Glimma (66), and FDR<0.05 was set as the threshold for determining significant differential gene expression. FAIR and CARE data management principles were followed.

Gene set enrichment analysis was carried out with lcpm values using GSEA software from UC San Diego and the Broad Institute (67)(68)

### scRNA-Seq analysis of E8.75 murine gut tube

The murine gut tube single cell RNA single cell RNA sequencing dataset used in this study was generated in a previously published manuscript from Nowotschin et. al. (42). Data was accessed using the GEO Series accession number GSE123046.

We normalized and scaled the unique molecular identifier (UMI) counts using the regularized negative binomial regression (SCTransform) (69). Following the standard procedure in Seurat’s pipeline, we performed linear dimensionality reduction (principal component analysis) and used the top 20 principal components to compute the unsupervised Uniform Manifold Approximation and Projection (UMAP) (70) (71). For clustering of the cells, we used Louvain algorithm (72) which were computed at a range of resolutions from 1.5 to 0.05. Molecular signature scores (including cell cycle classifications) were computed using Seurat wrapper functions (73). Cluster specific genes were calculated using MAST framework in Seurat wrapper (74).

### Xenopus explant studies

Xenopus experiments were performed according to Cincinnati Children’ Hospital Institutional Animal Care and Use Committee (IACUC) protocol CCHMC 2022-0026. Wild-type X.laevis adult frogs were purchased from the National Xenopus Resource (Woods Hole, MA; RRID:SCR_013713; strain Xla.NXR-WTNXR ; NXR_0031). Ovulation and in-vitro fertilization were performed as described (Sive et al., 2000) and embryos were staged by the Nieuwkoop and Faber (NF) normal table of Xenopus laevis development (75)

### *Xenopus* foregut explant dissections, RT-qPCR, and in situ hybridization

Foregut explants were micro-dissected from embryos of 2 separate fertilization clutches in 1×MBS (Sive et al 2000) + 50 μg/ml gentamycin sulfate (gent; MP Biochemicals 1676045) and the mesoderm/ectoderm layer was manually dissected away after explants were incubated for 5-10 minutes in 1X MBS+ 10 U/ml dispase (Corning Life Sciences 354235). Foregut endoderm explants were cultured in 0.5× MBS +0.2% fatty acid free BSA (Fisher BP9704) + 50 μg/ml gent with the following concentrations of factors: 0.1 or 1 μM DMH1 (Cayman Chemical 16679; dissolved in DMSO); 25nM RA (Sigma R2625; dissolved in DMSO); 50 ng/ml BMP4 (R&D Systems 314-BP-010); 500nM BIO (Cayman Chemical 13123; dissolved in DMSO). Explants were frozen (pools of n=4) for RT-qPCR or fixed for in situ hybridization at the corresponding stage of sibling embryo developmental age as judged by the Nieuwkoop and Faber (NF) normal table of *Xenopus laevis* development (75).

For RT-qPCR, pools of n=4 explants were pooled and frozen in triplicate to create 3 biological replicates per experimental group. RNA was extracted from each replicate (pool of 4 explants) using the Macherey-Nagel Nucleospin RNA isolation kit (MN740955.250) and 500 ng RNA was used in cDNA synthesis reactions using Superscript Vilo Mastermix (ThermoFisher 11755050), all according to the manufacturer’s instructions. qPCR reactions were carried out using PowerUp Mastermix (ThermoFisher A25742) on an ABI QuantStudio3 qPCR machine. *Xenopus* RT-qPCR primer sequences are listed below in supplemental table X1. Relative expression, normalized to the housekeeping gene odc and relative to untreated foregut endoderm explants, was determined using the 2−ΔΔct method. Graphs display the average 2−ΔΔctvalue ± standard deviation. Statistical significance (p<0.05) was determined using parametric two-tailed paired t-test. Each black dot in the RT-qPCR graphs represents an independent biological replicate containing n=4 explants.

In-situ hybridization of *Xenopus* explants was performed as described (Sive et al., 2000) with minor modifications. Briefly, explants were fixed for 3-4 hours at 4°C in MEMFA (0.1 M MOPS, 2 mM EGTA, 1 mM MgSO4, and 3.7% formaldehyde), washed 3× 5 min in MEMFA without formaldehyde, dehydrated directly into 100% ethanol and stored at −20°C for at least 24 hr. Proteinase K (ThermoFisher AM2548) on day 1 was used at 1 µg/ml for 5 min on explants; hybridization buffer included 0.1% SDS; RNAse A (ThermoFisher 12091021) used at 0.5 µg/ml; and anti-DIG-alkaline phosphatase antibody (Sigma 11093274910) was diluted 1:5000 in MAB buffer (100 mM Maleic acid, 150 mM NaCl, and pH 7.5) + 20% heat-inactivated lamb serum (Gibco 16070096) + 2% blocking reagent (Sigma 11096176001). Anti-sense DIG-labeled in-situ probes were generated using linearized plasmid cDNA templates with 10× DIG RNA labeling mix (Sigma 11277073910) according to the manufacturer’s instructions.

### Quantification and statistical analysis

Statistical methods pertaining to each figure are included in their respective accompanying figure legend. Unless otherwise indicated, each replicate (n) represents iPSCs differentiated simultaneously in separate wells. Unpaired, 2-tailed Student’s t tests were applied to analyze statistical significance between 2 groups of n = 3 or more samples. One-way ANOVAwas applied to analyze statistical significance between 3 or more groups of n = 3 or more samples. A P value of less than 0.05 was the cutoff for significant differences between groups.

## Acknowledgements

We extend our gratitude to Brian R. Tilton, Shari C. Brezinsky, and the entire BUSM Flow Cytometry Core and to Dr. Yuriy Alekseyev and the entire BUSM Microarray and Sequencing Resource Core, for their invaluable assistance. We would like to thank the entire Hawkins Lab; particularly Mary Lou Beerman and Andrew Berical, as well as constituents of the Center for Regenerative Medicine for insightful discussions and support. We are grateful to Greg Miller, Amelia Jay, and Marianne James for their comprehensive laboratory assistance as well as for their efforts in reprogramming and characterizing iPSC lines. This work was supported by NIH grant R01HL139799 and Cystic Fibrosis Foundation Grant HAWKIN20XX2 to F.J.H.; NIH grant R01HL158965 to L.I. Human iPSC maintenance and characterization was supported by NHLBI grant NO1: 75N92020C00005 and R24HL123828.

## Data Availability

The RNA-seq data discussed in this publication has been deposited at the Gene Expression Omnibus (GEO) database (accession numbers <u>GSE274939</u>)

## Author contributions

J.A.L and F.J.H. conceived the project, designed the experiments, and wrote the manuscript. J.A.L and T.M.M. preformed iPSC directed differentiations. L.I. and A.T. provided input and analysis for DOE experiments. A.J.J. procured resources and conducted additional experiments; P.S.B., F.W. and J.A.L. conducted bioinformatic analysis. S.A.R. and A.M.Z. preformed *Xenopus* explant and related experiments and provided critical input.

## Declaration of interests

The authors declare no competing interests.

## Notes

### Competing Interest Statement

The authors have declared no competing interest.

